# Dissociated neural tracking of visual and linguistic features during sign language processing

**DOI:** 10.64898/2026.12.02.770002

**Authors:** Justine Mertz, Jaimy Hannah, Giorgia Cantisani, Mirko Santoro, Geoffrey Besnard, Carlo Geraci, Ludovic Ducasse, Haozhe Ma, Meaghan McGoldrick, Giovanni M. Di Liberto, Jeremy Kuhn

**Affiliations:** Structures Formelles du Langage, CNRS, UMR 7028, Paris, France; School of Computer Science and Statistics, The University of Dublin, Trinity College, Dublin, Ireland; ADAPT Centre; Trinity College Institute of Neuroscience, The University of Dublin, Trinity College, Dublin, Ireland; Trinity Centre for Biomedical Engineering, Ireland; Sciences et Technologies de la Musique et du Son Laboratory, CNRS, IRCAM, Sorbonne Université Paris, France; Institut Jean Nicod, CNRS, EHESS, ENS-PSL

**Keywords:** Neural tracking, Sign language, Linguistic encoding, Temporal Response Function

## Abstract

In the present study, we investigated neural entrainment to continuous French Sign Language (LSF) using EEG, testing whether neural tracking reflects linguistic processing beyond visual motion. Deaf signers and hearing non-signers viewed forward and backward LSF videos. We extracted global motion features based on luminance changes across video frames, as well as linguistic annotations (sign onsets), and modelled neural responses using Temporal Response Functions.

The full model including visual and linguistic features revealed a main effect of condition and a group by video interaction, with higher prediction accuracy for forward videos in signers only. Crucially, adding linguistic features significantly improved model performance: correlation gain was greater for deaf signers in the forward video condition than for all other conditions, especially in frontal regions. Finally, feature weights in the TRF model allowed characterization of the temporal dynamics for each feature. No group differences emerged in the temporal profiles of the visual features alone. Analysis of sign onsets, however, showed enhanced neural responses in signers, with greater negativity between 66-500 ms, mirroring previous findings in the ERP sign language literature.

These findings indicate that neural tracking of sign language is dependent on knowledge of the language and driven by linguistic structure above and beyond low-level visual dynamics.

**Significance Statement:** The brain tracks visual features of sign language in a similar manner to acoustic properties of spoken language. Here we demonstrate for the first time that the brain also encodes linguistic properties of sign. Using the Temporal Response Function framework, we isolated the neural signature of sign onset processing in deaf signers above and beyond visual properties of the signal. Our findings validate earlier coherence-based results, establish an explicit coupling between the cortical areas implicated in those studies and linguistic representations, and characterize their temporal dynamics during continuous, naturalistic sign language perception. The methods employed here open the door to a new generation of studies probing the neural bases of visual language processing at multiple levels of linguistic representation.

## Introduction

Neural electrical activity in the human brain synchronizes with spoken languages during listening, a phenomenon known as the neural tracking of speech. This tracking has been shown to involve multiple abstraction levels, from low-level acoustic features like the acoustic envelope (Aiken & Picton, 2008; Ding & Simon, 2012; Lalor et al., 2009) and acoustic onsets (Brodbeck et al., 2018; Daube et al., 2019), to higher-level linguistic properties like phonological (Carta et al., 2024; Di Liberto et al., 2015, 2023; Menn et al., 2023), syntactic (Brennan, 2016; Brennan & Hale, 2019), and lexical features (Brodbeck et al., 2018; Ding et al., 2016, 2017). This mechanism is thought to support the segmentation and integration of linguistic structure over time (Gwilliams et al., 2018, 2022, 2025) and has become a powerful tool for studying language processing with continuous streams. Yet almost the entirety of this work has focused on auditory speech, leaving open a fundamental question: whether and how neural tracking of visual and linguistic properties emerge in response to sign languages, which are fully-fledged natural languages processed entirely through the visual modality.

Past neurophysiology work on sign language has primarily relied on event-related potentials (ERPs) elicited by discrete linguistic events, such as semantic or syntactic violations. These studies have shown that the brain processes sign language using mechanisms that are broadly compatible with those engaged for spoken language, with neurophysiology components known for spoken language and reading, such as the N400 and P600 (Kutas & Federmeier, 2011), also emerging for several sign languages (e.g., Capek et al., 2009; Emmorey et al., 2022; Hosemann et al., 2013). However, ERPs are typically derived using controlled paradigms involving the discrete presentation of single words or phrases, preventing the study of the neural tracking of sign language, where continuous streams are required.

A small number of recent studies have investigated the neural tracking of sign language, albeit with a focus on low-level visual properties. That work, using coherence metrics applied to electroencephalography (EEG; Brookshire et al., 2017) and magnetoencephalography (MEG; Rivolta et al., 2025), found a robust relationship between low-level visual properties of signed videos and low-frequency neural response, detecting stronger stimulus-response coherence in fluent signers than non-signers. Specifically, Brookshire et al. (2017) introduce the Instantaneous Visual Change (IVC), a time series capturing global pixel-level luminance change across video frames, which is discussed as analogous to the amplitude envelope in speech (see Brookshire et al., 2017, for a comparison of IVC and speech envelope in different languages). The authors showed that this metric was sensitive to the distinction between signers and non-signers, with signers exhibiting stronger coherence than non-signers specifically at frontal scalp sites, which the authors interpreted as reflecting top-down control based on knowledge of the sign language. Rivolta et al. (2025) found a similar result using MEG, where the stimulus-brain coherence was measured using body articulators (e.g., hand, head, and torso movement), finding an increased coherence in the right temporal cortex when the sign language could be understood. In both cases, that increased coherence could reflect the neural processing of linguistic properties of sign language, but it could also index an increased coherence of low-level visual properties, possibly due to increased attention of subjects who understand the content of the signed stimuli. Brookshire et al. (2017) argued against a purely attentional account based on frontal vs. occipital scalp distribution, but this argument remains indirect, as the coherence analysis does not explicitly model linguistic information.

In this study, we aim to isolate neural signatures of linguistic processing during the viewing of sign language streams. For spoken language, low-level perceptual features (e.g., the acoustic envelope) are highly correlated with linguistic features (e.g., word onsets, phonological features); neural synchronization with these perceptual features may thus reflect tracking of the perceptual features themselves, or of the correlated linguistic features (Ding et al., 2014). For sign language, it is highly plausible that a similar correlation exists between low-level visual features (e.g., the IVC) and linguistic features, given the role that movement plays in defining the syllable structure of sign languages (Brentari, 1998). The increased centro-frontal coherence with IVC reported by Brookshire et al. (2017) in signers could thus reflect tracking of the visual signal, of correlated linguistic features, or of both. Critically, while the coherence metric adopted in previous work measures overall stimulus-neural synchrony, that method does not dissociate visual and linguistic contributors. Here, we use the Temporal Response Function (TRF) framework to model the stimulus-EEG relationship using multiple stimulus features simultaneously, disentangling these correlated visual and linguistic contributions to the neural tracking. In doing so, we aim to characterize the way the human cortex encodes both visual and linguistic properties of sign language during the watching of continuous video streams.

Visual tracking was expected to emerge, compatibly with previous research using basic visual features (Lalor et al., 2009), facial movement during speaking (O’Sullivan et al., 2017), and coherence analyses relating sign language with low-level visual features (Brookshire et al., 2017; Rivolta et al., 2025). Crucially, for people who know the language, we hypothesized that the neural signal would also track word-level linguistic properties, for which robust neural signatures have been measured in the speech neurophysiology literature (Brodbeck et al., 2018; Broderick et al., 2018; Heilbron et al., 2022). EEG signals were recorded from deaf signers and hearing non-signers as they watched videos in French Sign Language (LSF), a sign language not previously examined in the neural tracking literature. Both groups were exposed to identical visual input, but only signers had access to its linguistic content. A control condition was also included, where the videos were played backward, hindering word-level processing and serving as a within-participant control. A TRF model combining low-level visual features and a higher-level linguistic feature (sign onset) was estimated for each participant. We hypothesized that deaf signers, but not hearing non-signers, would show a robust neural signature of sign onsets in forward videos, reflecting the neural tracking of the linguistic structure and distinct from visual tracking. Even though backward signing is much more intelligible than backward speech (Bosworth et al., 2020), we expected less linguistic processing in deaf signers and no linguistic processing at all for backward videos in hearing non-signers.

Finally, the TRF weights produced by the model allowed us to characterize the time-course of the neural response to each contributing feature, thus allowing comparison to the temporal dynamics of linguistic encoding previously reported for sign and spoken language. We hypothesized the existence of a single neural component with a shape compatible with the response to the spoken counterpart (Broderick et al., 2018; Ip et al., 2026; Zhang et al., 2020), possibly with different neural generators from speech and at latencies compatible with the N400 responses reported in sign-language ERP studies (Emmorey et al., 2022; Hosemann et al., 2013).

## Materials and Methods

### Participants

The study was undertaken in accordance with the Declaration of Helsinki and was approved by the CERES committee of Paris Descartes University. The experiment was carried out in a single session for each participant at the *Ecole Normale Supérieure*, in Paris (France). Two groups of individuals participated in the EEG experiment: deaf signers who know LSF (target group) and hearing non-signers who do not know any sign language (control group). Fourteen deaf signers participated in our study (7 females, mean age = 36.36 years, range = 24–45). All deaf signers reported using LSF on a daily basis, except for one who reported using it often. Six of them had hearing aids and/or cochlear implants at the time of testing. Four participants were native signers (i.e., they had at least one deaf parent and were exposed to LSF from birth), four were early signers (i.e., exposure to LSF between 1 and 5 years of age), and six were late signers (i.e., exposure after 6 years of age). One late signer was native in Catalan Sign Language and reported fluency in both Spanish Sign Language (LSE) and LSF. The hearing non-signers group included twenty individuals (10 females, mean age = 36.45 years, range = 19–50) who reported having no previous exposure to any sign language. All participants were volunteers who received monetary compensation for their participation. They all reported having normal or corrected-to-normal vision.

### Stimuli

The stimuli consisted of 14 videos signed in LSF by a deaf male, L.D. (co-author), right-handed native signer, recorded using a video camera at 720p, 30 fps, with no audio. All videos were recorded in the same session under identical lighting conditions. Video durations ranged from 143 seconds (2m23s) to 482 seconds (8m2s; mean duration = 274.5 seconds). To ensure register variation in our stimuli, the videos covered three types of content: documentary/article (n = 9), storytelling (n = 3), and description of art (n = 2). The 14 videos were pseudo-randomly assigned to two conditions: 11 forward and 3 backward videos.^1^ For each participant, the backward videos were determined by one of four predefined, non-overlapping sets of three videos, selected at random. Together, these sets covered 12 of the 14 videos; the remaining two videos were excluded—and thus always presented forward—because their durations differed markedly from those of the other videos (a table summarizing the content and length of the videos is provided in SI Table S1). The order of presentation was then randomized for each participant, with the constraint that the first video was always presented in the forward condition. As a result, the overall stimulus set and total duration (64’03”) were the same for every participant, while the presentation order and which videos served as controls varied between participants.

### Experimental procedure

Participants gave written consent after a detailed explanation of the study and completed a metadata questionnaire administered by the experimenter, who is fluent in LSF. Deaf signers were asked to remove their hearing aids and turn off cochlear implants when applicable to minimize electrical noise and avoid any problems when installing the electrodes. Participants sat in a darkened, soundproof booth at a comfortable distance from a Display++ monitor (120 Hz,1920 × 1080 pixels, 32 inches; Cambridge Research System, Rochester, UK) placed outside the booth and viewed through a window to reduce electronic noise. After viewing the instructions, participants were asked to watch the 14 videos. EEG data were simultaneously recorded from sixty-four scalp electrodes digitized at 2048 Hz using a BioSemi Active Two system. Optimal synchronization was achieved with a customized analog system based on a photodiode. Two electrodes, CMS and DRL, served as active grounding electrodes. Six external electrodes were placed on the left and right mastoids, at the temples, and above and below the right eye.^2^ Participants were instructed to minimize motor movement during the videos and wait for inter-trial intervals or breaks after the 5th and the 10th videos to do so. To encourage and control for attention, a comprehension question was presented after each video; two possible answers were displayed as pictures, and participants selected the answer using a mouse (**Figure 1A**). Comprehension accuracy was computed as the proportion of correct responses within each participant and condition (forward: 11 trials; backward: 3 trials). Instructions and comprehension questions were provided in written French for hearing non-signers and signed in LSF for deaf signers.

**Figure 1.**
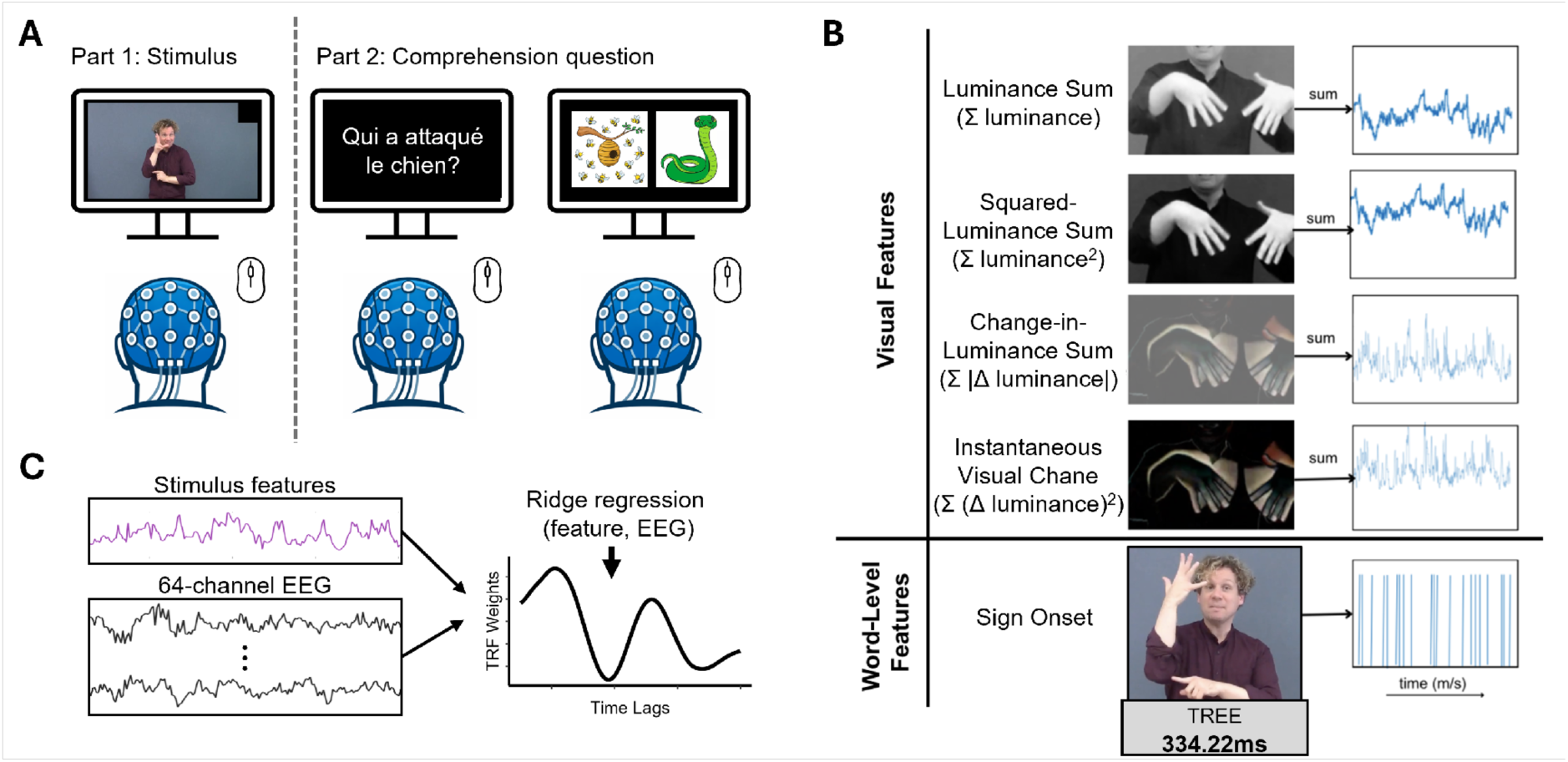
(A) Experimental procedure. Participants were presented with signed videos (stimulus signed by Ludovic Ducasse, co-author) and responded to a comprehension question after each video by selecting the correct answer among two pictures. **(B) Visual and word-level features.** The visual features were calculated based on the luminance of each pixel in a given frame (Luminance Sum: sum of luminance of each pixel; Squared-Luminance Sum: the sum of the squared luminance value for each pixel; Change-in-Luminance Sum: the sum of the absolute frame-to-frame difference in luminance for each pixel; Instantaneous Visual Change (IVC): the sum of the squared absolute difference in luminance from one frame to another for each pixel). One word-level feature was also included, sign onset, consisting of a vector of zeros and ones, where value one indicates the time of sign onset (e.g., the sign TREE appeared at 334.22 ms). **(C) Analysis pipeline.** Stimulus features were mapped to the 64-channel low-frequency EEG signal using ridge regression, resulting in regression weights representing the Temporal Response Function (TRF) across a range of time lags. TRFs were derived for deaf signers and hearing non-signers separately.

### EEG data preprocessing

Neural data were pre-processed and analyzed using custom MATLAB (MathWorks) scripts based on the publicly available resources of the Cognition and Natural Sensory Processing (CNSP) initiative (https://cnspworkshop.net/). All data were organized into the Continuous-events Neural Data (CND) structure (Di Liberto et al., 2024), a framework for sharing and analyzing neural data from experimental designs involving continuous streams as stimuli. EEG data were band-pass filtered between 0.5 and 16 Hz (matching the frequencies used by Brookshire et al., 2017a) using zero-phase shift Butterworth filters of order 4. The filtered EEG data were then downsampled to 30 Hz to match the frame rate of the videos. EEG channels with excessive noise (more than three standard deviations away from the mean) were replaced by a spherical spline interpolation of the surrounding channels (Perrin et al., 1989). EEG data were re-referenced to the average of the two mastoid channels.

### Stimulus Features

Visual features were derived in MATLAB from pixel-wise luminance values across frames separately for the forward and backward videos. For each pixel, four values were calculated: luminance, luminance squared, absolute value of frame-to-frame change in luminance, and squared frame-to-frame change in luminance. The results of the pixel-wise calculations were summed across the frame to result in one value per feature per frame, producing a time-series for each of four features: Luminance Sum, Squared-Luminance Sum, Change-in-Luminance Sum, and Instantaneous Visual Change (IVC; the sum of the squared change in luminance). While Luminance Sum and Squared-Luminance Sum index the overall brightness of each frame, Change-in-Luminance Sum and IVC capture how much each pixel changes between consecutive frames. As the background and lighting were constant across the videos, these changes primarily reflect the movement of the signer (hands, arms, face and body), making them a proxy for the amount of visual motion in the signal (Brookshire et al., 2017). These four features were included because the visual system is known to respond to each of them (e.g., Luminance: Lalor et al., 2006; IVC: Brookshire et al., 2017). Although they may index different characteristics of the signal, we did not have specific expectations regarding their individual contributions, as they are not the central focus of our research question. Because the TRF is a linear model, features corresponding to different, non-linearly related transformations of the stimulus should be included separately to more comprehensively capture the variability in visual change. In speech research, for instance, the envelope and its derivative are both included as separate features in the TRF, even though they are mathematically related, because the model treats them linearly (see Daube et al., 2019). We therefore included all four visual features as separate predictors rather than relying on IVC alone.

Word-level features, i.e., sign onsets and offsets, were manually coded by one native signer of LSF (G.B.) using ELAN Software (https://archive.mpi.nl/tla/elan). The methods for sign onset annotation were agreed upon between G.B., C.G., a hearing signer, and M.S., a deaf signer (both fluent L2 LSF signers, native signers of Italian Sign Language). Considering that signs are made of four major articulatory components co-occurring simultaneously at the beginning of a sign (handshape, orientation, location and movement), it rarely happens that these four parameters are fully aligned temporally. Therefore, the lexical movement (i.e., the internal movement of a sign, not the transition between signs) was used to detect sign onset.^3^ G.B. and C.G. annotated 7 utterances (20% of one video), corresponding to 190 glosses: after identifying and correcting a few inconsistencies (e.g., number of signs in fingerspelled names or numbers), they reached significant agreement (*t*-test comparison of the duration of signs and transitions between the two annotators: *p* < 0.05). For the backward videos, the original sign onset and offset times were flipped in time, with each sign’s offset in the original video serving as the onset in the backward version. For both types of videos, all frames containing an onset were marked with 1 and all other frames with 0 resulting in vectors matched in length and timing to the visual features. **Figure 1B** shows a graphical description of the four visual features and the sign onset feature.

### Coherence Analysis

The cortical coherence between IVC and EEG was calculated to replicate Brookshire et al. (2017a). All forward video trials were concatenated for each participant with the first and last 15 samples trimmed from each trial to avoid discontinuities due to onset responses. Both IVC and EEG were then filtered into 11 overlapping frequency bins centered on values starting from 0.5 Hz, including frequencies in the range (0.8*f, 1.25*f), where f is the center frequency f = 2^n^ for n ∈ {−1, −0.5, 0, …, 3.5} (we only omitted the 16 Hz centering frequency used in the original paper since this is higher than the Nyquist frequency in this analysis due to the video frame rate). Instantaneous phase and power were calculated using the angle and absolute value of the Hilbert transform respectively. These were then used to calculate coherence (see Brookshire et al., 2017a). We also computed null distributions for each participant by randomly shifting the IVC feature and computing the coherence 100 times, then taking the mean of all these randomly shifted coherences. We examined coherence specifically in frontal and occipital channels, visually approximating the clusters used by Brookshire et al. (2017a).

### Temporal Response Function Analysis

TRFs were used to model the relationship between the stimulus features and the EEG signal (Ding et al., 2014; Lalor et al., 2009; **Figure 1C**). TRFs were estimated using lagged linear regression, which estimates the impulse response that maps the stimulus features into the EEG signal at multiple time lags; this allows us to quantify the quality of the model via prediction correlations at each scalp channel, and to analyze the regression weights at each channel and stimulus-response time latency. The analyzed window was set to -100ms (to capture possible anticipatory neural activations before the stimulus) to 600ms (to reflect neural reactions to the stimulus). TRF models were fit separately for each participant and each video condition using a leave-one-out cross-validation procedure across trials. The TRF model calculation included a ridge regularization, where the optimal value of the regularization parameter (*λ*) was determined via an exhaustive search of a logarithmic parameter space from 0.01 to 100 on the training fold, for each cross-validation iteration. The optimal *λ* defined as the parameter that yielded the highest prediction correlation (Pearson’s *r*) between true and predicted EEG data (Crosse et al., 2016).

The main analysis in the present study involved a multivariate TRF model including all four visual features as well as the word-level feature. EEG prediction correlations were taken as an index of neural tracking strength, enabling the comparison of tracking in deaf signers and hearing non-signers across the two video conditions (forward and backward). TRF weights for the forward videos were examined in both groups to assess the temporal dynamics of the response to the different features. To assess the specific contribution of the word-level feature, we also computed a TRF model including only the visual features, subtracting the EEG prediction correlations of that visual-only model from those acquired in the full model for each participant and each EEG channel. This EEG prediction gain is an index of the EEG variance reflecting uniquely sign onset (as opposed to visual features). To be comprehensive, even though it is not crucial to our research question, we also ran a post-hoc analysis to compare the different onset types (sign onset vs. transition onset; Figure S1) in forward videos in deaf signers, and another one to identify the importance of each visual feature (Figure S2) in forward videos comparing deaf Signers and Hearing non-signers.

### Statistical analyses

All statistical analyses were conducted in R (R Core Team, 2021). For the behavioral analysis (comprehension accuracy), we used a split-plot ANOVA. Significant *F*-values were followed up with Wilcoxon signed rank tests.

For the coherence analysis, we tested for significant cortical coherence in each frequency bin. Paired t-tests were computed for each frequency bin across all subjects to compare the mean coherence across cluster channels to the corresponding null coherence. These t-tests were false discovery rate (FDR) corrected for the number of frequency bins. Independent samples *t*-tests were then run to compare coherence between deaf signers and hearing non-signers within the frontal and occipital clusters in those frequency bins where significant cortical entrainment occurred.

For the TRF models, split-plot ANOVAs were used to test for differences in the average prediction correlations across all channels between groups (deaf signers and hearing non-signers; between-subjects factor) and video conditions (forward and backward; within-subjects factor). These were followed up with paired *t*-tests for any significant interactions. Independent sample *t*-tests were used to test for differences in the TRF weights for each feature of interest (visual and word-level features) at each time lag (FDR corrected) for the EEG channels corresponding to the centers of the frontal and occipital clusters from the coherence analysis (Fz and Oz respectively).

## Results

### Comprehension questions

Comprehension accuracy was expected to be higher in the forward than the backward condition for deaf signers, while hearing non-signers were expected not to understand the content in either video condition. Statistical analysis on the comprehension scores confirmed that hypothesis, indicating a statistically significant video-condition × participant-group interaction (split-plot ANOVA: *F*(1, 64) = 17.19, *p* < 0.001). The main effect of participant-group was significant (*F*(1, 64) = 20.78, *p* < 0.001) whereas the main effect of video-condition was not significant (*F*(1, 64) = 2.46, *p* = 0.122). Post hoc comparisons on the behavioral comprehension scores indicated that deaf signers performed at 92% and 62% in forward and backward videos respectively, while hearing non-signers performed at 51% and 60% respectively. Accuracy in the forward condition was significantly higher than in the backward condition for deaf signers (Wilcoxon signed-rank test, V = 91, *p* = 0.002). In contrast, no significant difference between conditions was observed for hearing non-signers (V = 72.5, *p* = 0.232), suggesting that video direction did not reliably affect their performance. These results indicate that the forward/backward manipulation selectively affected performance in deaf signers, consistent with their access to the linguistic content of the videos. Since the hearing non-signers have no knowledge of LSF, these results alone cannot be used to determine if participants were paying attention to the videos. This minor limitation in the paradigm should be avoided in future studies (see Rivolta et al. 2025 for an example of a language-independent measure).

### Coherence

Statistically significant cortical coherence was measured for both groups (deaf signers and hearing non-signers) and both scalp clusters (frontal and occipital). In the frontal cluster, cortical coherence was higher than the null distribution (derived via 100 random shifts of the IVC, see **Methods**) in the first three frequency bins (*f* = 0.5 – 1 Hz) for both groups (all *p* < 0.05, FDR corrected). Similar to Brookshire et al. (2017), coherence measurements were marginally higher for the deaf signers group than the hearing non-signers group in the frequency bin centered at 0.71 Hz (*t*(33) = -1.82, *p* = 0.042, uncorrected; **Figure 2A**). The coherence did not significantly differ between the groups in any other frequency bins (all *p* > 0.1). In the occipital cluster, cortical coherence was significantly greater than the null coherence in the first 9 frequency bins (*f* = 0.5 – 8 Hz) for both groups (all *p* < 0.05, FDR corrected). This coherence did not significantly differ between the deaf signers group and the hearing non-signers group (all *p* > 0.1; **Figure 2B**), again compatible with the findings by Brookshire et al. (2017).

**Figure 2.**
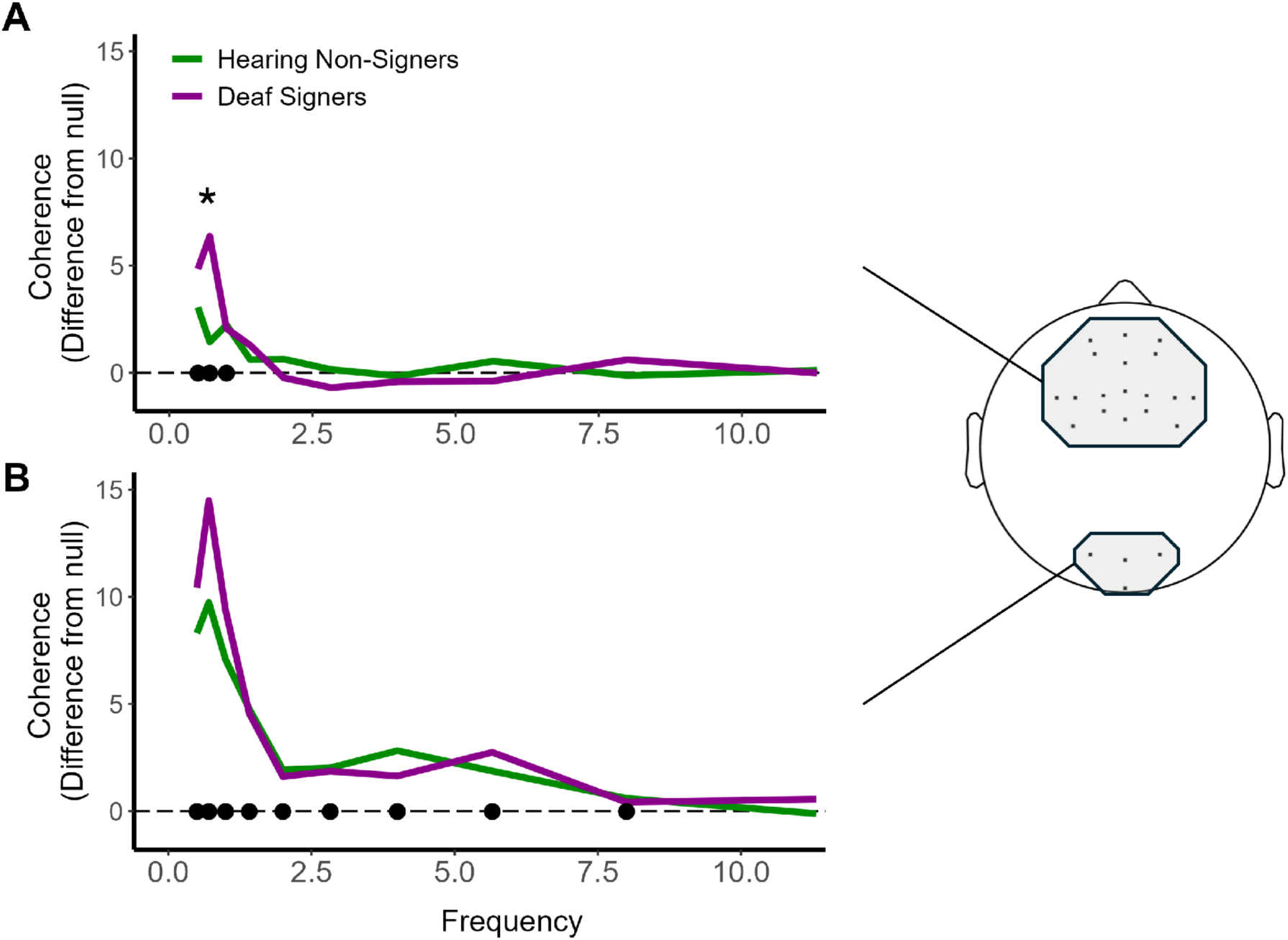
Coherence analyses – replicating Brookshire et al. (2017). (A) Statistically significant IVC-EEG coherence was measured in frontal channels for both groups in the first three frequency bins (black dots; all p < 0.05, FDR-corrected). Coherence was significantly stronger in deaf signers (purple) than hearing non-signers (green) for the frequency bin centered at 0.71 Hz (p = 0.042; indicated by *). (B) Statistically significant coherence was measured in occipital channels for both groups in the first nine frequency bins (black dots; all p < 0.05, FDR-corrected). The coherence did not significantly differ between groups.

### Temporal Response Function

TRFs were estimated to describe the stimulus-EEG mapping by considering all five features, including four visual features and one word-level feature. EEG prediction correlations were derived, describing the strength of the stimulus-EEG mapping (i.e., neural tracking). EEG prediction correlations were averaged across all scalp channels to produce a single indicator of neural tracking per participant and condition. Statistical analyses on that neural tracking measurement indicate a statistically significant main effect of video-condition (forward vs. backward video; *F*(1, 32) = 11.16, *p* = 0.002) and a video-condition × participant-group interaction (*F*(1, 32) = 5.99, *p* = 0.020). Specifically, the EEG prediction correlation was significantly higher for the forward videos than the backward videos in the deaf signers group (post hoc paired *t*-test, *t*(13) = 3.83, *p* = 0.002)), while no statistically significant different emerged in the hearing non-signers group (*t*(19) = 0.69, *p* = 0.499; **Figure 3A**).

**Figure 3.**
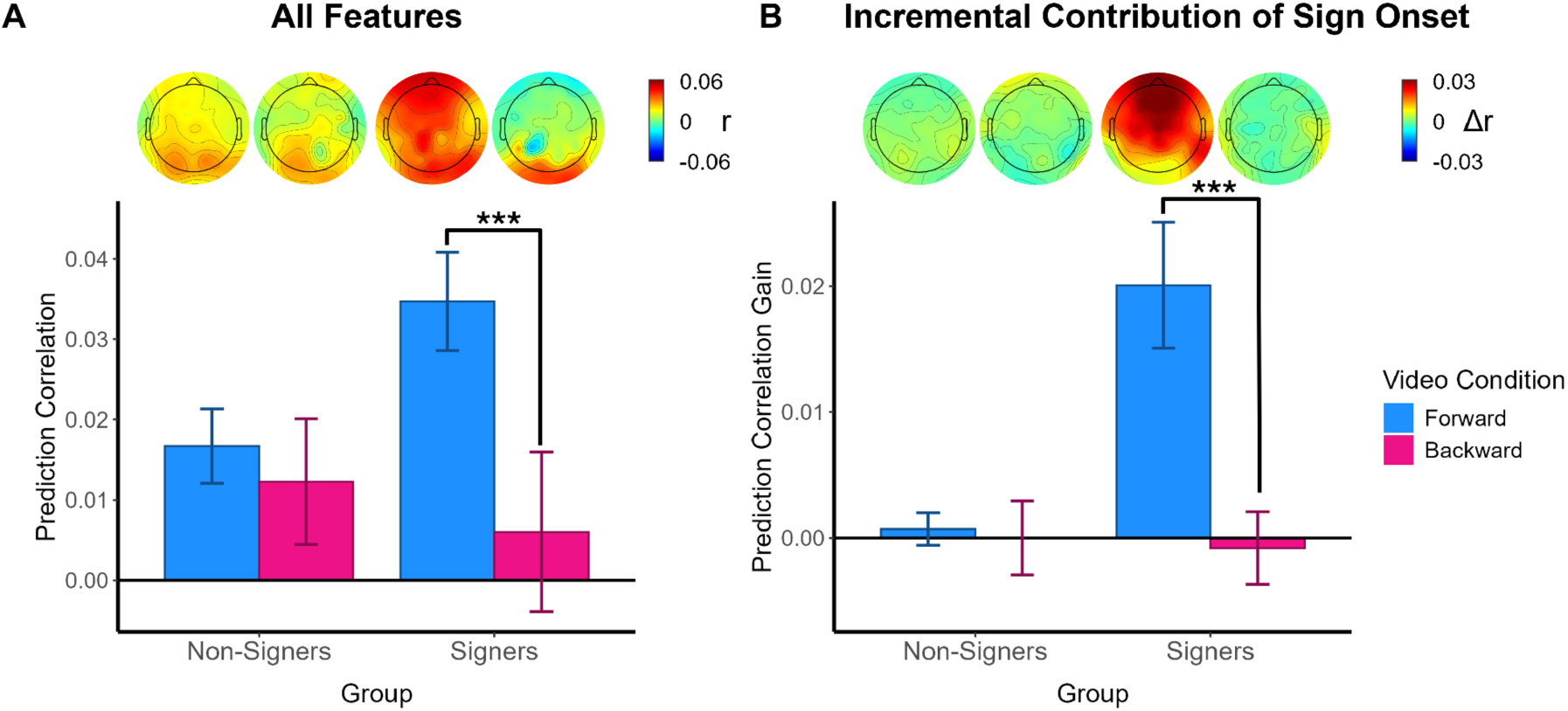
EEG prediction correlations for deaf signers and hearing non-signers watching the forward (blue) and backward (magenta) videos. A) Full TRF model including all visual and word-level stimulus features. B) Difference in prediction correlations between the full model and visual features model (prediction gain).

We also computed the difference in prediction correlations between the full model and visual features model to isolate the unique contribution of sign onsets to neural tracking. We found statistically significant main effects for both participant-group (*F*(1, 32) = 15.94, *p* < 0.001) and video-condition (*F*(1, 32) = 27.81, *p* < 0.001), and a significant video-condition × participant-group interaction (*F*(1, 32) = 24.32, *p* < 0.001). Specifically, the EEG prediction correlation was significantly higher for the forward videos than the backward videos in the deaf signers group (post hoc paired *t*-test, *t*(13) = 5.63, *p* < 0.001), while no statistically significant difference emerged in the hearing non-signers group (*t*(19) = 0.31, *p* = 0.759; **Figure 3B**).

Because the TRF weights estimate the contribution of each input feature at each time point, these weights allow us to characterize the time-course of the neural response to sign onset. We compared the weights for each feature of the full model across groups in the forward-video condition, examining both temporal dynamics and magnitude. For simplicity of presentation, we show the average TRF weights across all visual features, the weights for IVC (the key feature in Brookshire et al., 2017), and the weights for sign onset. We used paired *t*-tests to compare the weights across the two groups at each time lag. The weights for the visual features did not differ significantly between groups at any time lag (all *p* > 0.05; **Figure 4A** and **4B**). For sign onset, the deaf signers group (purple) showed a significantly larger negativity than the hearing non-signers (green) at both electrodes (Fz and Oz) at time lags from 66.7 to 500 ms for Fz and 66.7 to 433.33 ms for Oz (all *p* < 0.05, FDR-corrected; **Figure 4C**, shaded grey region), with the negativity peaking between 250 and 300 ms.

**Figure 4.**
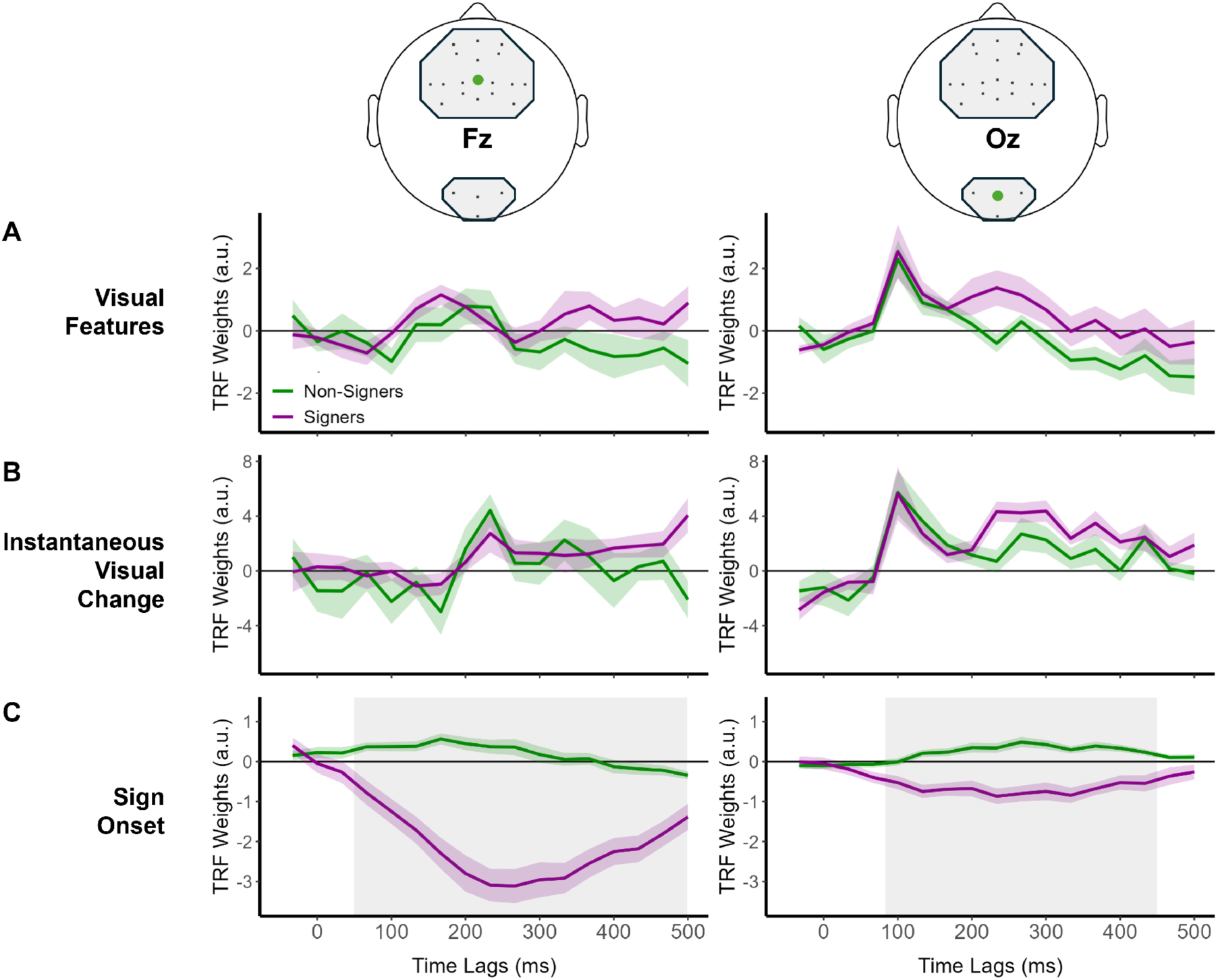
Regression weights for the full TRF model in the forward-video condition, for the mean of all A) Visual Features, B) IVC, and C) Sign Onset. TRFs are shown for a selected channel in the frontal cluster (Fz; left) and occipital cluster (Oz; right). Results for deaf signers are represented in purple, for hearing non-signers in green. Grey shaded areas indicate statistically significant differences between the two groups.

## Discussion

Sign languages exhibit linguistic structures comparable to those of spoken languages, encompassing phonological components as well as complex morphological and syntactic organization (Quer et al., 2017; Sandler & Lillo-Martin, 2006). The primary difference lies in the modality of communication: rather than relying on the auditory-vocal channel, signers use the hands, body, and face to produce linguistic content and the visual system to process it (see Brentari, 2002 for a detailed comparison of the auditory vs. visual systems). Unlike spoken languages, however, sign languages do not produce a single, quasi-periodic signal generated by a primary articulator (as the speech envelope reflects the rhythmic alternation of the vocal tract); instead, they are characterized by a high degree of simultaneity across multiple articulators—the two hands, the face, and the upper body—each potentially carrying distinct linguistic information. These (and other) differences with spoken language make sign language an ideal testbed for investigating aspects of language neurophysiology that are independent and unique to a given communication modality. Investigating that question, however, requires neural measurements of spoken and signed language that are sufficiently robust to distinguish low-level auditory/visual processes from neural representations of language.

This study brings us one step closer to that possibility by revealing that neural tracking to low-level visual properties and to sign onset can be clearly separated using non-invasive electrical measurements of brain activity, pinpointing a robust neural signature of sign onset processing (**Figure 3B**). The TRF framework enabled the separation of a neural signature of linguistic processing (sign onset) from correlates of visual processing. The resulting neural index of sign onset was validated by comparing its measurement across deaf signers and hearing non-signers, and by comparing forward and backward videos. As hypothesized, our analyses detected a neural tracking of sign onsets uniquely in deaf signers when presented with forward signed videos.

### Isolating neural signatures of linguistic processing

Previous work using stimulus-neural coherence proposed two key topographical clusters reflecting the neural processing of sign language: an occipital cluster that was active regardless of linguistic processing, and a centro-frontal cluster, where coherence below 5 Hz was stronger in presence of linguistic processing (signers vs. non-signers; Brookshire et al., 2017). We tailored our experiment to the closest EEG study—Brookshire et al. (2017)—to make our results as directly comparable as possible. Our study thus replicates that result directly by running the same coherence analysis on a new dataset using a different sign language (LSF instead of ASL in Brookshire et al., 2017-). Similar to previous work, however, the coherence analysis alone is insufficient to determine whether the increased coherence in centro-frontal sites reflects the processing of linguistic properties or an enhanced representation of visual properties. In addition, it cannot be ruled out that it reflects, at least in part, greater attentional engagement in signers relative to non-signers who were unable to understand the content. Our TRF analysis pushes beyond that by explicitly isolating the neural tracking of a key linguistic property, sign onsets, pinpointing centro-frontal scalp areas as the key sites reflecting that particular linguistic feature, rather than a simple increase in visual processing (**Figure 3B**). While there are also strong conceptual similarities with Rivolta et al. (2025), direct comparison is limited by substantial methodological differences, including the imaging technique (MEG vs. EEG), the features used to characterize the signed signal (motion capture of individual articulators vs. global visual change and sign onsets), and the frequency bands examined. For these reasons, differences in topographic patterns between our results and those of Rivolta et al. should be interpreted with caution and do not necessarily reflect differences in the underlying neural processes.

Examination of the TRF weights for sign onset provides a valuable characterization of the temporal dynamics for visual and sign onset responses to sign language (**Figure 4**). We note that, deaf signers showed larger TRF components than hearing non-signers in both frontal (Fz) and occipital (Oz) regions, with a substantially stronger effect over frontal than occipital areas. Two tentative interpretations of this pattern can be considered. One possibility is that the occipital effect may reflect residual visual processing that was not fully captured by the visual features included in the model; however, since the sign-onset weights are estimated after regressing out the visual features, little genuinely visual signal should remain at occipital sites, making a distinct occipital source unlikely. An alternative possibility, which we speculate is more plausible, is that the frontal and occipital neural signatures of sign onsets may reflect the same underlying neural source whose activity is diffused across the scalp due to volume conduction. Two observations are consistent with this interpretation: (a) the timing, shape, and direction of the effect, which appears similar at both sites, and (b) the topography of the EEG prediction gain (**Figure 3B**), which seems to indicate a single cluster centered in centro-frontal scalp areas, which we assume consistent with a common generator rather than two functionally distinct contributions. We emphasize, however, that these interpretations remain speculative, and future studies using source-level analyses on a larger participant cohort will be needed to disentangle these two possibilities and to determine whether the negativity originates from a single fronto-central generator or from spatially distinct sources reflecting visual and linguistic processing respectively.

Previous work also proposed an alternative approach to go past the limitations of IVC coherence measurements, consisting of extracting distinct visual signals for individual articulators and measuring how coherence measurements change in presence or absence of language processing (bimodal bilinguals *vs*. non-signers; Rivolta et al., 2025). Using motion tracking and MEG, that work found an increased coherence in the right temporal cortex specifically for linguistically relevant articulators (e.g., the hands), compared to a non-linguistic articulator (the base of spine). However, the movement of any articulator generates visual change regardless of its linguistic role, so its kinematic signal inevitably conflates linguistic *and* low-level visual information. Because Rivolta et al. (2025) relied on coherence with each articulator’s movement, greater coherence for a linguistically relevant articulator cannot be unambiguously attributed to linguistic processing rather than to a stronger response to the visual change that articulator produces. The TRF analysis conducted in the current study moves beyond this framework by *directly* modelling the contribution of distinct stimulus features—visual and linguistic—within a single predictive model, while also providing a time-resolved estimate of the neural response to these features.

### The time-course of sign language processing

For discrete-event ERP paradigms, N400 negativities have been observed to occur “earlier” and be more diffuse for sign languages compared to spoken languages (Emmorey et al., 2022; Hosemann et al., 2013). The reason for this is because the phonological cues of word onsets are themselves more diffuse for signed languages than for spoken languages: sign onset is typically defined as the moment at which the hand reaches the target location in space or on the body, but information allowing lexical access is already available in the transition movement prior to this moment: in stimuli used by Hosemann et al. (2013), the hand reaches its target location an average of 313 ms after the handshape starts to change and 185 ms after the handshape has reached its target configuration. Hosemann et al. (2013) and Emmorey et al. (2022) demonstrate that this information is used for lexical access, with negativity onsets occurring at or even before the sign onset (as defined in terms of hand location) when sign transitions are available. The time course of these negativities becomes sharper and later, paralleling results from spoken language, when video stimuli are clipped to exclude the transitional movement (Emmorey et al., 2022).

In the present study, the TRF weights for sign onset in deaf signers show a negativity with a similarly diffuse and early time course when compared to equivalent paradigms for spoken language. Specifically, we observe a negativity peaking between 250 and 300 ms, with an onset at 50 ms (cf. Figure 4). In contrast, similar continuous paradigms for spoken languages have revealed a negativity peaking around 350 ms, with an onset at 200 ms (Broderick et al., 2018). Our results are thus consistent with the sign language ERP literature, and consistent with the possibility that signers make use of predictive information in the transitional movement.

For spoken language, we further note that continuous paradigms typically result in word-level components at earlier latencies than discrete-event ERP paradigms (e.g., Broderick et al., 2018; Di Liberto et al., 2021), possibly due to the presence of context that aids processing via predictive mechanisms in continuous speech streams. For the sign language data, we do not have clear evidence of any such difference between our results to those of discrete-event ERP paradigms, but this possibility could be further investigated in future work.

## Conclusions and future directions

The present study focused on sign onset as a higher-level linguistic feature, demonstrating that this single predictor is sufficient to reveal a clear dissociation between visual and linguistic processing in the neural signal.^4^ This is a promising result, as it paves the way for a richer characterization of how the brain encodes the multidimensional structure of sign language. Notably, just as the speech or sign envelope is highly correlated with linguistic features, word/sign-onsets (a linguistic feature) are themselves correlated with many further linguistic features (semantic, morphological, phonological). Future work could thus extend the present approach with additional such features, e.g., semantic dissimilarity or phonological features, as additional predictors in the TRF model, building on the demonstration that ERP responses are sensitive to such parameters (Gutiérrez et al., 2012; Meade et al., 2018). Similarly, on the visual side, the low-level features used here could be complemented by more explicit kinematic measures derived from optical flow or pose estimation (e.g., OpenPose; Cao et al., 2021), which would help further disentangle articulator motion from other sources of visual change. Such extensions would ideally involve larger participant cohorts, providing greater statistical power to detect more fine-grained effects.

Studies on large diverse cohorts would also enable the investigation of how variability within the deaf signing population shapes the neural tracking of linguistic features, including factors such as age of exposure to LSF or the use of hearing aids or cochlear implants. Such an approach would move beyond categorical signer/non-signer comparisons and provide a more nuanced understanding of how individual linguistic experience modulates the neural encoding of sign language. The deaf signing population is naturally heterogeneous: native signers born into deaf signing families represent only a small proportion of deaf individuals (approximately 5%; Costello et al., 2006; Mitchell & Karchmer, 2004), and most deaf children acquire sign language at varying ages and through varying communicative environments, resulting in substantial inter-individual variability in linguistic competence.

In conclusion, this study demonstrates that the human neural system encodes linguistic properties of sign language in a manner that is dissociable from purely visual properties of the signal, and that this encoding is specific to those with knowledge of the language. Using a TRF framework, these findings (a) validate earlier findings based on coherence metrics, (b) establish an explicit coupling between the cortical areas implicated in those studies and linguistic representations, and (c) provide the first characterization of their temporal dynamics during continuous, naturalistic sign language perception. The methods employed here open the door to a new generation of studies probing the neural bases of visual language processing at multiple levels of linguistic representation.

## Acknowledgments and funding sources

We warmly thank Ludovic Ducasse, the Deaf consultant who signed our video stimuli, and all the participants who volunteered for our study.

The research was conducted at the Institut Jean Nicod and the Laboratoire des Systèmes Perceptifs (École Normale Supérieure). This study was funded by the grant ANR-17-EURE-0017 FrontCog, where J.K. was supported by the European Research Council H2020 (grant No. 788077; Orisem), and G.C. by the Advanced ERC grant NEUME-787836. G.D.L. and J.H. conducted this research with the financial support of Research Ireland at ADAPT, the Research Ireland Centre for AI-Driven Digital Content Technology (https://www.adaptcentre.ie/) at Trinity College Dublin (grant 13/RC/2106_P2). J.M. did so under the Fyssen Foundation grant, with financial support from the Laboratoire de Linguistique Formelle, the French Investissements d’Avenir-Labex EFL program (ANR-10-LABX-0083) contributing to the IdEx Université Paris Cité (ANR-18-IDEX-0001), the Cologne Center of Language Sciences (CCLS) and the German Research Foundation (DFG) as part of the SFB1252 “Prominence in Language” (Project-ID 281511265), project A04 “Dynamic modelling of prosodic prominence” at the University of Cologne.

## Footnotes

1 While the uneven distribution of forward/backward videos does not change anything for non-signers, as neither is understood, it does for deaf signers. However, we needed enough time of forward videos for signal analysis, and including more backward videos would have made the experiment too long.

2 Supplementary materials including EEG data, stimulus features, and analysis scripts are available at [link Zenodo will be available on publication].

3 We chose movement following Brentari (1998), who identifies the internal movement of a sign as the core prosodic component originating the syllable of a sign. This annotation strategy is based on this phonetic and phonological justification, but other strategies could have been used as well.

4 It should be noted that, while we chose the movement component to identify sign onsets, other strategies could have been used (e.g., onset of target handshape), and this strategy could be as promising as the one used in the current study.

