## Supporting Information for "Dissociated neural tracking of visual and linguistic features during sign language processing"

#### Table S1. List of the stimuli

The table summarizes the media names, length, topic, type of content, the correct and incorrect answer, and the content question (translated in English). The greyed lines correspond to the two videos that were not presented in the backward condition.

| Code | Time | Topic | Style | Correct answer | Incorrect answer | Question |
| --- | --- | --- | --- | --- | --- | --- |
| V01 | 0:04:30 | Koko the gorilla | Article | Cat | Dog | What kind of animal did Koko take care of? |
| V02 | 0:07:32 | International Visual Theatre | Article | 40 years | 25 years | What anniversary is the IVT celebrating? |
| V03 | 0:03:38 | Martha's Vinyard | Article | English | French | What was the origin of the first deaf person on the island? |
| V04 | 0:03:08 | Dinosaurs | Article | Two | Four | How many major events led to the extinction of the dinosaurs? |
| V05 | 0:05:23 | Young artists on Instagram | Article | Instagram | Facebook | What was the first social media platform that allowed young people to sell art or develop an interest in it? |
| V06 | 0:04:11 | Stonehenge | Article | Sun | Moon | According to the first theory, what was Stonehenge used to celebrate? |
| V07 | 0:08:02 | Laurent Clerc | Article | London | Paris | Where did Sicard, Massieu, Clerc, and Gallaudet meet? |
| V08 | 0:05:06 | Renewable energy | Article | Wind turbines | Solar | What kind of green energy produces no waste? |
| V09 | 0:02:42 | Cybele | Description of art | Left arm and head | The two legs | Which part of the statue's body was removed? |
| V10 | 0:02:23 | The Struck-by-Lightning Oak | Description of art | Owl | Squirrel | Which animal is in the tree? |

| | | | | | | |
| --- | --- | --- | --- | --- | --- | --- |
| V11 | 0:03:48 | Domesticated horses | Article | Eurasia | Africa | In which region did scientists conduct their search to find the origin of domestic horses? |
| V12 | 0:04:48 | Frog, where are you? | Storytelling | Bees | Snake | Who attacked the dog? |
| V13 | 0:03:19 | The Road Worker and the Diamond | Storytelling | Pirate | Policeman | Who took the road worker to England? |
| V14 | 0:05:33 | Sylvester and Tweety | Storytelling | Grandmother | Cat | In the end, who's in the birdcage? |
| | 1:04:03 | | | | | |

### SI Post-hoc analysis

#### Comparison of different onset types

We ran two univariate TRF models using either sign onset or transition onset in the Deaf Signers group (forward videos only). We found that using the sign onsets resulted in marginally higher prediction correlations than transition onsets (Wilcoxon signed rank test; $V = 83$, $p = 0.058$). The topographies of the two onset types are also very similar (see Figure S1).

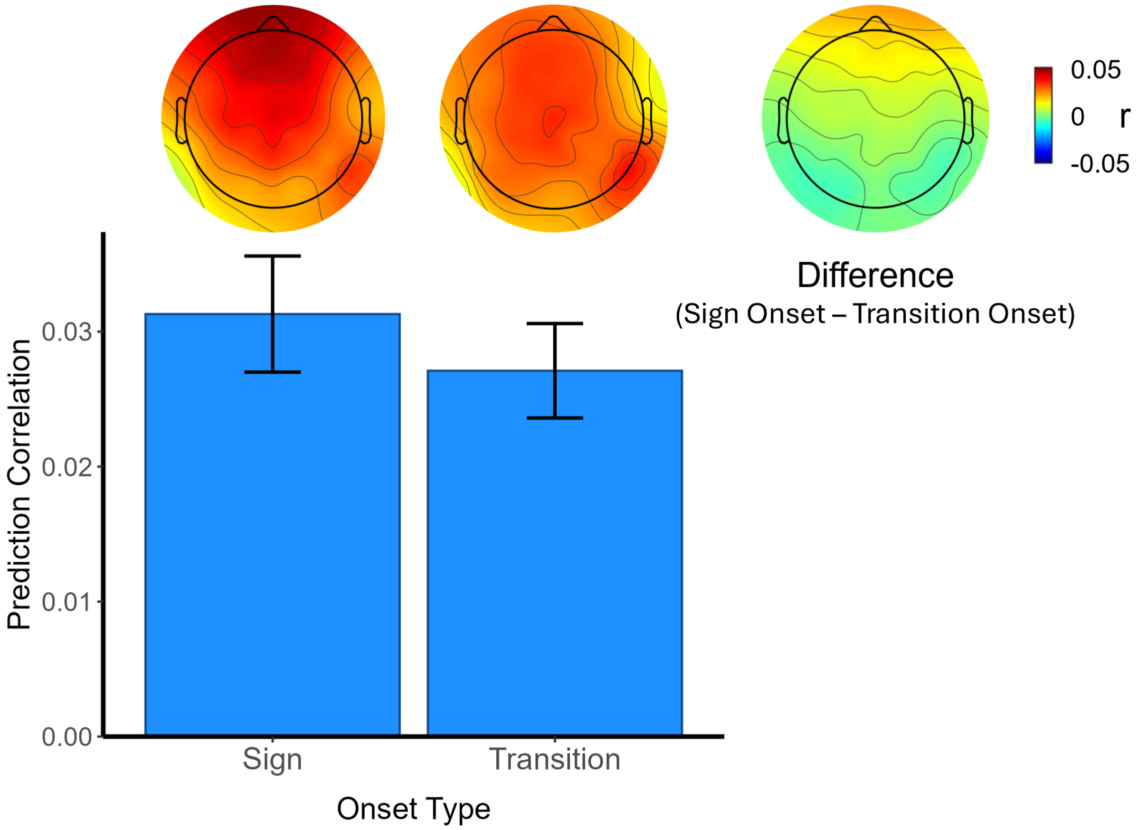


**Figure S1.** Comparison of prediction correlations for sign onsets (left) and transition onsets (right) for the Deaf Signers watching forward videos.

#### Feature Importance for All Visual Features

As with sign onset, we also assessed the unique contribution of each visual feature to the full model (which included Luminance, Squared Luminance, Change in Luminance, IVC, and word onset) in both groups for the forward videos. We found that the change in prediction correlation for IVC was significantly different from 0 for both groups (FDR-corrected Wilcoxon signed rank tests; $V = 105$, $p < .001$ for Deaf Signers; $V = 199$, $p < .001$ for Non-Signers). When compared to the full model, no other features had significant unique contributions ($p > 0.05$ for all other visual features in both groups; see Figure S2).

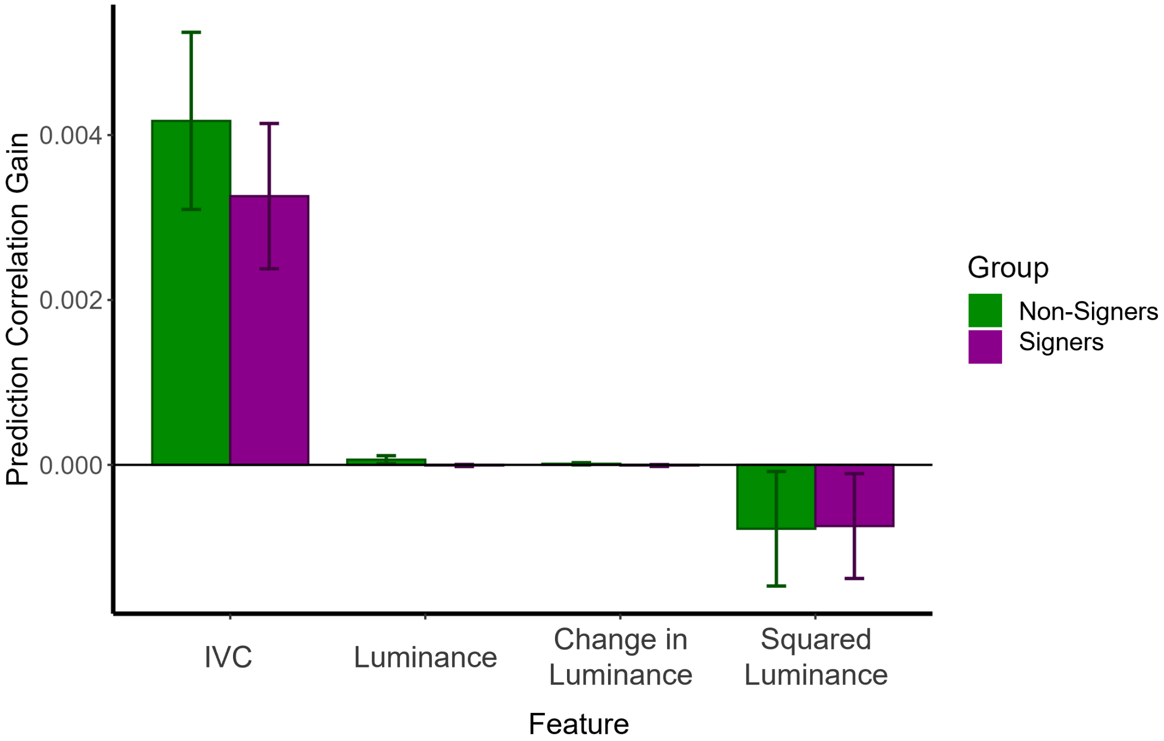


**Figure S2.** Incremental contribution of individual visual features.
